# Epistatic rescue does not generalise between regions of the same protein, and standard cross-validation hides it

**DOI:** 10.64898/2026.12.03.771172

**Authors:** Rashin Gholijani Farahani, Azam Bastanfard

**Affiliations:** Department of Computer Engineering, KA.C., Islamic Azad University, Karaj, Iran

**Keywords:** epistasis, compensatory mutation, deep mutational scanning, fitness landscape, cross-validation, data leakage

## Abstract

A mutation that cripples a protein can be rescued by a second substitution elsewhere in the sequence, and which substitutions rescue which backgrounds is a central question for both protein engineering and the study of compensatory evolution. We ask whether rescue measured in one part of a protein tells us anything about rescue in another part, using the His3 combinatorial deep mutational scan, in which twelve segments of a single enzyme were assayed as separate libraries, and the combinatorially complete folA landscape. Two biological results emerge. The first is that rescue information is strongly local. A candidate substitution’s mean effect across other damaged backgrounds *within the same segment* predicts its effect on a held-out background far better than its effect on the wild type does, and this holds even when the training backgrounds share no mutation with the target (Δ*ρ* = +0.230 ± 0.029, *t* = +8.0), while across segments the same information is worth less than nothing. The second is that evolutionary coupling strength, the standard prior for where epistasis should live, does not predict where epistasis is found (*ρ* = *−*0.039, *p* = 0.12, *n* = 1564 double mutants). Both results are invisible under the cross-validation design the field uses. Grouping held-out data by genetic background, which is the careful choice, leaves gradient boosting at *ρ* = 0.556 ± 0.012, while grouping by protein segment collapses the same model, features and metric to *−*0.040 ± 0.010. The collapse appears for ridge regression, random forests and a neural network alike, is largest for the strongest learner, and survives every feature ablation we tried, so it is a property of the split rather than of any leaky column. It also reverses conclusions. Under background grouping the trained models appear to beat an untrained alignment score (0.380 ± 0.012) by nearly half, and under segment grouping all of them lose to it. In folA, which is a single three-residue site with no region structure, measurement on the target background does pay, rising monotonically with assay budget to *ρ* = 0.419 ± 0.059 at twenty assays against an additive null of 0.192. We recommend region-held-out evaluation as the default whenever a landscape permits it.

## 1. Introduction

Most amino-acid substitutions reduce protein function, yet damaged proteins are not evolutionary dead ends. A second substitution, often far from the first in sequence, can restore part of what was lost. These compensatory or rescuing mutations matter twice over. They are the mechanism by which deleterious alleles persist and accumulate in natural populations, and they are the practical problem faced by anyone trying to repair or redesign a protein variant that does not work.

The question that follows is whether rescue is predictable. Deep mutational scanning now measures fitness for hundreds of thousands of multi-mutant genotypes, which makes the question empirical rather than theoretical, and a growing body of work trains models on these landscapes. The setting that matters for both applications above is conditional on a background. Given a particular damaged variant, which further substitution helps? This is harder than ranking single mutants against the wild type, because the effect of a substitution depends on the background it lands in. In His3 the effect of roughly 80% of substitutions is background-dependent [1].

Recent work has characterised the phenomenon in detail. Jiang et al. [2] analysed the His3 scan and found that about one in ten non-functional missense genotypes can regain function through an additional substitution, and identified a class of *super-compensatory* substitutions that raise fitness across diverse genetic backgrounds; they report that compensatory potential correlates with structural features and with evolutionary conservation. Their analysis is correlational, and one of its reviewers asked directly whether such substitutions can be predicted by variant-effect predictors. That is the question we take up.

The predictive side of that question has a literature of its own, and it is largely cautionary. Dieckhaus and Kuhlman [3] show that protein stability models accurate on single substitutions fail to capture the epistatic component of double mutants, which is precisely the component rescue consists of. Woolley et al. [4] place a ceiling on what zero-shot variant-effect prediction can deliver in engineering settings, and Ding et al. [5] argue that protein foundation models should be judged by the experimental decisions they improve rather than by correlation alone. Closest to the present work, Kolchina et al. [6] evaluate 95 zero-shot predictors on the epistatic subsets of 53 ProteinGym assays and find that none beats a baseline built from single mutants alone. They exclude supervised models from the comparison on the argument that such models exploit protein-specific labels rather than any understanding of the landscape. We take that argument as a hypothesis and test it, since the split we describe below is what turns it into a measurement. Where measurements are available, approaches differ in how they spend them. Faure and Lehner [7] fit interpretable energetic models with explicit coupling terms to deep mutational scans, Beck et al. [8] meta-learn across assays so that a handful of measurements on a new protein can be used in context, and active-learning schemes choose which variants to assay next [9]. Each of these is evaluated on a split of the kind we examine below, which is part of why we examine it.

In taking it up we found that the answer depends almost entirely on a choice that is usually treated as a technicality. A combinatorial landscape is not a set of independent variants. Two damaged backgrounds that differ by a single substitution share most of their candidate second-site mutations and nearly all of their descriptive features. Holding out variants at random therefore leaks, and the obvious remedy, holding out whole genetic backgrounds, is the split a careful reader would ask for. We show that it is not enough, and that the amount it leaves behind is not a correction at the margin but the entire signal.

His3 is unusually suited to showing this. The library was built as twelve independently assayed segments of one enzyme [1], which gives a natural partition of the protein into regions that share an assay, an organism and a fitness scale but no positions. Holding out a whole segment asks a model to predict rescue at positions it has never seen, which is exactly what is required of it in the application. We contrast this with folA [10], a combinatorially complete landscape over nine nucleotides spanning three amino-acid sites, where there is no region to hold out and where, as it turns out, the conclusions run the other way.

This paper makes four contributions. The first is biological. Rescue information is local to a protein region and does not transfer across regions, and a control shows that within-region transfer is genuine rather than an artefact of overlapping genotypes. The second is a negative result. Evolutionary coupling strength does not predict where epistasis occurs. The third is methodological. Background-grouped cross-validation retains essentially all of the leakage, the effect is model-independent and not attributable to any single feature, and it reverses the ranking of methods. The fourth is a budget-resolved demonstration, in a landscape dense enough to support it, of when measuring the target background is worth the assays.

## 2. Materials and methods

### 2.1. Datasets

*His3 / IGPD*.. Pokusaeva et al. [1] assayed twelve segments of *Saccharomyces cerevisiae* His3 as separate combinatorial libraries of amino-acid states drawn from orthologous sequences. We used the processed release distributed by the authors.^1^ Genotypes are encoded as segment sequences with mutations relative to *S. cerevisiae* given as position-plus-residue, without the wild-type letter; we recovered the wild-type residue at each of the 141 mutated positions from the accompanying variant table. The alignment’s *S. cerevisiae* row agrees with that table at all 206 tabulated positions and the supplied evolutionary-coupling file agrees at all 35,144 entries, so the numbering is verified rather than assumed. Retaining gap-free genotypes with no mutation in the designed constant middle, no stop or frameshift, and substitutions to the twenty standard residues leaves 721,779 genotypes, among them 231 single and 2,152 double mutants. Fitness is the published scaled value (0 = nonsense median, 1 = wild type).

*folA / DHFR*.. Papkou et al. [10] measured fitness under trimethoprim for essentially all 4^9^ variants of a nine-nucleotide window spanning *Escherichia coli* dihydrofolate reductase sites 26–28; we used the copy redistributed with a subsequent analysis from the same group.^2^ Collapsing synonymous codons by an inverse-variance weighted mean gives 9,261 amino-acid genotypes, 8,000 of them free of stop codons, with 57 single and 1,083 double mutants relative to the wild-type triple A26/D27/L28. We rescaled fitness to the His3 convention, 0 = median stop-codon genotype and 1 = wild type, so that a single damage threshold serves both landscapes. Note that under trimethoprim the wild type is not the optimum, and ranks 607th of 9,261. Baheti et al. [11] have since reanalysed the same landscape at the nucleotide level and report that pairwise epistasis there is *fluid*, switching character with the surrounding background, that global epistasis is weak overall (*R*^2^ *≈* 0.13) and concentrated at two catalytically important nucleotides, and that what is predictable from a background’s fitness is the *distribution* of effects around it rather than the effect of any particular substitution. Our folA question is the complementary one. Given that distribution, how many assays on the background itself are needed before a specific candidate can be ranked?

### 2.2. Task

A *background g* is a measured genotype whose fitness falls below a damage threshold, set throughout at 0.9, i.e. at least 10% below wild type. Its *candidates* are the second-site mutations *m* for which the genotype *g* + *m* was also measured. The quantity to be predicted is the rescue

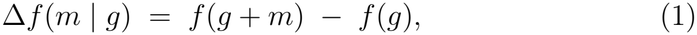

and the task is to rank a background’s candidates by Δ*f*. We report the Spearman correlation between predicted and measured Δ*f* computed *within* each background and then averaged over backgrounds; standard errors are taken across backgrounds, which are the independent units. In His3 this yields 979 backgrounds with at least fifteen measured candidates, and 15,480 background–candidate pairs, spread over all twelve segments.

### 2.3. Cross-validation designs

We compare two groupings and hold everything else fixed, so that the rows, the features, the model, the hyperparameters and the metric are the same in both.

- Grouped by genetic background. All pairs belonging to one background fall on the same side of the split (5 folds).
- Grouped by protein segment. All backgrounds in one of the twelve segments are held out together, so the model is asked about positions it has never seen (12 folds, leave-one-segment-out).

### 2.4. Predictors

The *additive null* scores a candidate by its measured fitness as a single mutant on the wild type, and it is the non-additive signal to beat. The *zero-shot PSSM* scores a candidate by log *f*_*p*_(*a*) *−* log *f*_*p*_(wt) from the 569-species His3 alignment supplied with the data, and since it requires no training it is invariant to the split. The *lookup* predictor scores a candidate by its mean measured Δ*f* across other backgrounds. The *few-shot local* predictor is a ridge regression fitted only on *K* candidates revealed at random from the target background.

Trained models use two feature blocks. The *biophysical* block has fourteen columns, which are changes in hydropathy, residue volume, charge and polarity, proline and glycine flags, sequence position, distance to the background’s mutated positions, background fitness, the number of background mutations, and the additive feature. The *evolutionary* block has five, which are the PSSM score, positional entropy, summed coupling at the position, maximum coupling to a background position, and the summed PSSM of the background. Models are ridge (*α* = 10), histogram gradient boosting (300 iterations, learning rate 0.08, minimum 20 samples per leaf), a random forest (300 trees) and a multilayer perceptron (64–32, early stopping).

## 3. Results

### 3.1. Rescue information does not cross a region boundary

Figure 1 shows the central result. Under background-grouped cross-validation, gradient boosting reaches *ρ* = 0.556 ± 0.012 against measured rescue, and under segment-grouped cross-validation the same model with the same features reaches *−*0.040 ± 0.010. Ridge falls from 0.187 ± 0.010 to *−*0.215 ± 0.011, the random forest from 0.543 ± 0.012 to *−*0.007 ± 0.009, and the neural network from 0.496 ± 0.012 to *−*0.005 ± 0.009. Every model class loses its signal once the held-out positions are genuinely unseen, with ridge overshooting into negative correlation, and the size of the drop tracks the capacity of the learner. It is 0.60 for gradient boosting, 0.55 for the forest, 0.50 for the network and 0.40 for ridge. Capacity buys leakage rather than generalisation.

**Figure 1:**
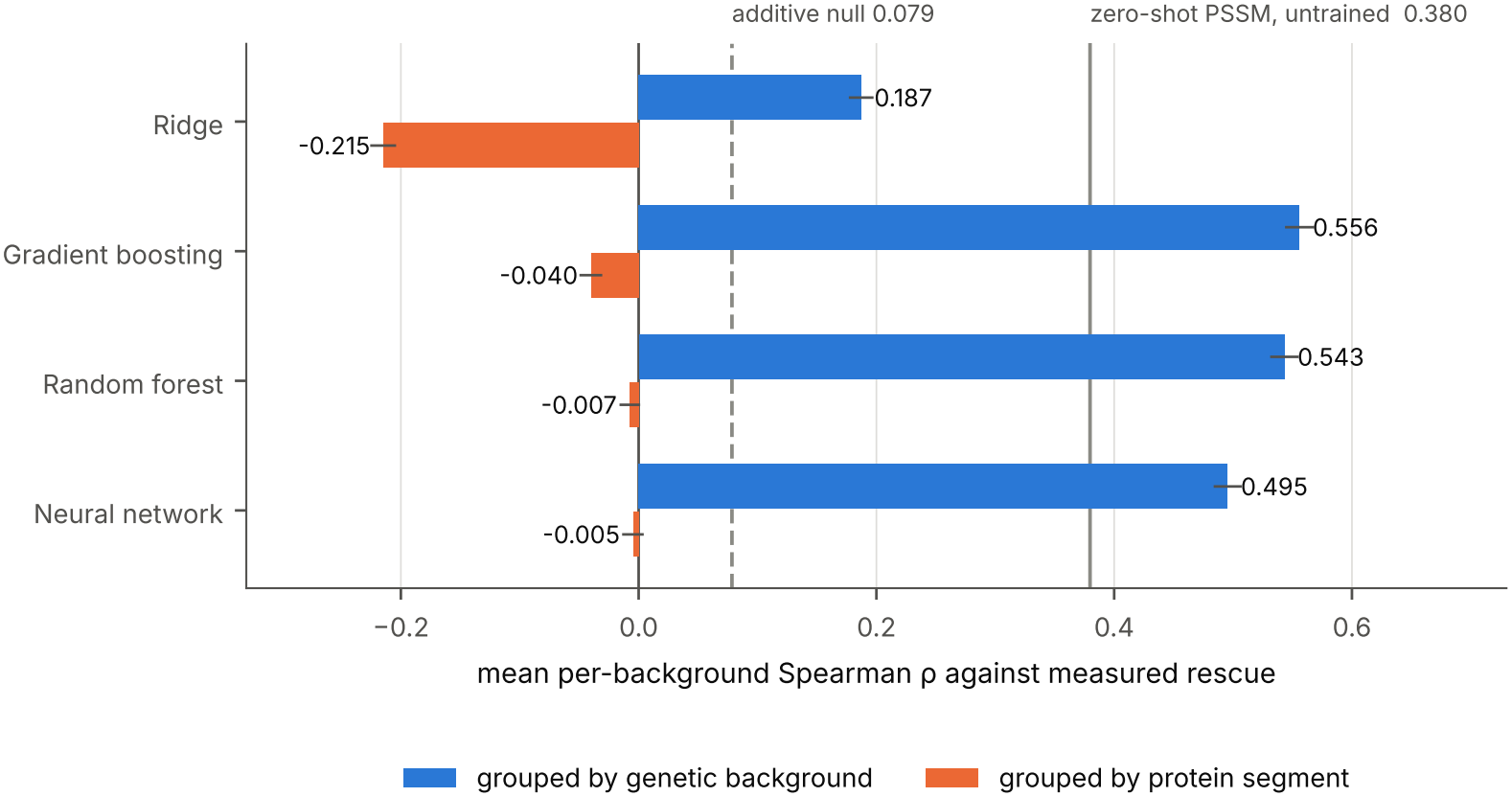
Four model classes evaluated on the same 979 His3 backgrounds and 15,480 pairs, differing only in how folds are grouped. The reference lines are the additive null and the untrained alignment PSSM, both invariant to the split. Error bars are standard errors across backgrounds.

Two controls rule out the obvious alternatives. Segment-held-out training pools are smaller than background-held-out ones, but matching their size still leaves a gap of +0.058 ± 0.008 (*t* = +7.4, *n* = 276), so volume is not the explanation. Ranking backgrounds by candidate count also placed 187 of the top 300 in a single segment, so all analyses here use either all 979 usable backgrounds or a segment-balanced sample.

Within a region, by contrast, transfer is real. The lookup predictor scores a candidate by its mean measured Δ*f* on other damaged backgrounds in the same segment, and it reaches *ρ* = 0.405 where the additive null reaches 0.097. Restricting its training backgrounds to those sharing *no mutation* with the target, so that no overlapping genotype can be read off, it still beats the additive null by +0.230 ± 0.029 (*t* = +8.0, *n* = 220). Across segments the same pooling is worth less than nothing, and leave-one-segment-out transfer scores *−*0.052 ± 0.025 below the additive null (*t* = *−*2.1).

The biological reading is that a substitution’s rescuing behaviour is a property of its local structural neighbourhood rather than of the substitution itself. Knowing that a residue change rescues damage in one part of His3 does not tell you how it behaves in another part, even though both parts were measured in the same assay, in the same organism, on the same scale.

### 3.2. The ranking of methods reverses with the split

The practical consequence is shown in Figure 2a. Under background grouping, trained models stand at 0.55 to 0.58 against 0.380 for an untrained alignment score that requires no measurements at all. Under segment grouping the best of them reaches 0.176 and all of them lose to it. A split that inflates a number is a nuisance, but a split that reverses which method a reader should choose defeats the purpose of the benchmark.

**Figure 2:**
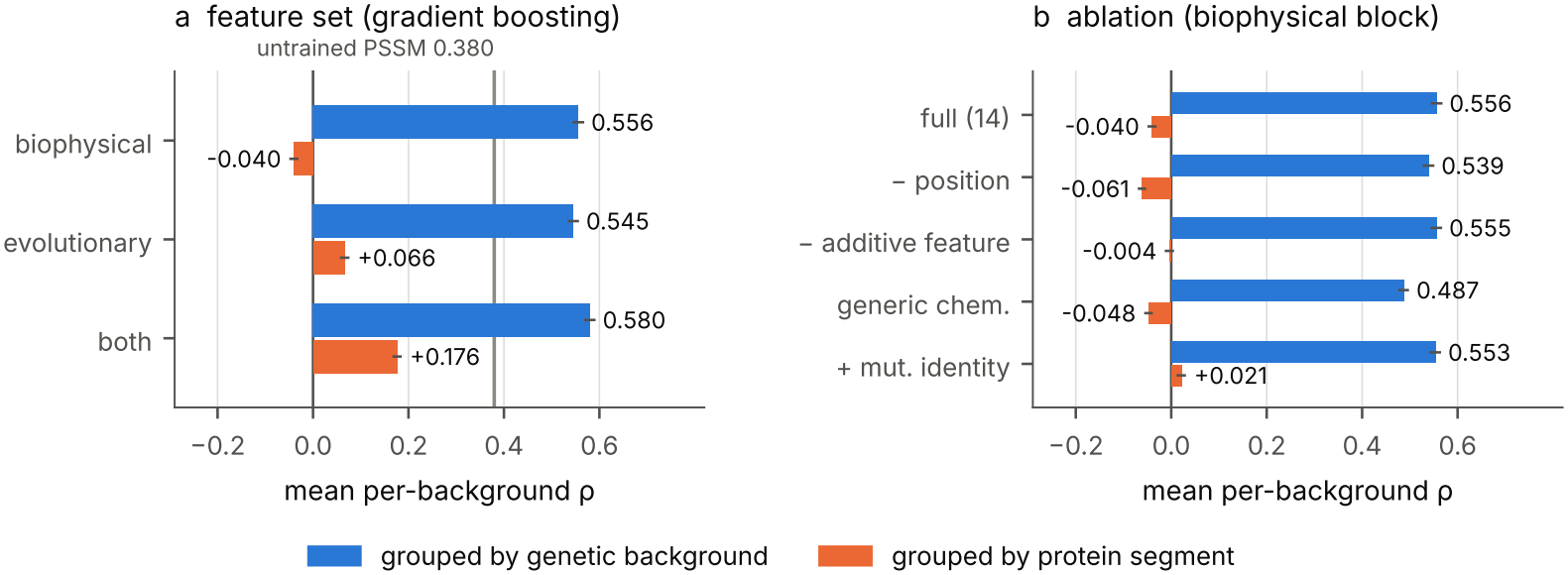
(a) Feature blocks under both groupings, with the untrained PSSM for reference. (b) Ablations of the biophysical block. The gap between groupings never falls below 0.53.

Adding the evolutionary block to the biophysical one lifts the region-held-out score from *−*0.040 to 0.176 ± 0.010, so evolutionary information is the part that partially survives a region boundary. It survives better untrained than trained. Gradient boosting given *only* the evolutionary block scores 0.066 ± 0.010 across regions, while the PSSM column inside that block scores 0.380 on its own. Fitting on other regions teaches region-specific weightings that do not transfer, and the fitted model ends up worse than the single feature it was handed.

### 3.3. The leak has no single carrier

A natural guess is that one column is responsible, either the position index or the additive feature, which is in effect a per-mutation lookup. Neither is (Figure 2b). Removing position leaves the gap at 0.600, removing the additive feature leaves it at 0.559, reducing the block to generic chemistry leaves 0.534, and adding an explicit target-encoded mutation identity, computed within training folds only, leaves 0.532 and adds nothing the model had not already extracted.

We attribute the leak to near-duplication of rows rather than to any feature. Two backgrounds differing by one substitution have almost the same background fitness, overlapping candidate sets and nearly identical feature vectors, so a flexible learner recovers the target by proximity whatever the columns are called. Feature hygiene cannot fix this, and only the split can.

### 3.4. Evolutionary coupling does not locate epistasis

If epistasis were concentrated between evolutionarily coupled positions, the locality we observe would have a ready explanation and a ready predictor. It does not. Across the 1,564 double mutants whose two single mutants are both measured and whose position pair carries a coupling score, coupling strength is uncorrelated with the magnitude of epistasis (*ρ* = *−*0.039, *p* = 0.12, see Figure 3). Signed epistasis against coupling gives +0.025 and sequence separation +0.018. Mean |*ε*| among the top-decile coupled pairs is 0.112 against 0.110 for the rest, and no decile departs from the overall mean. The test is well powered, and it says that the field’s standard prior for where epistasis should be found does not hold here.

**Figure 3:**
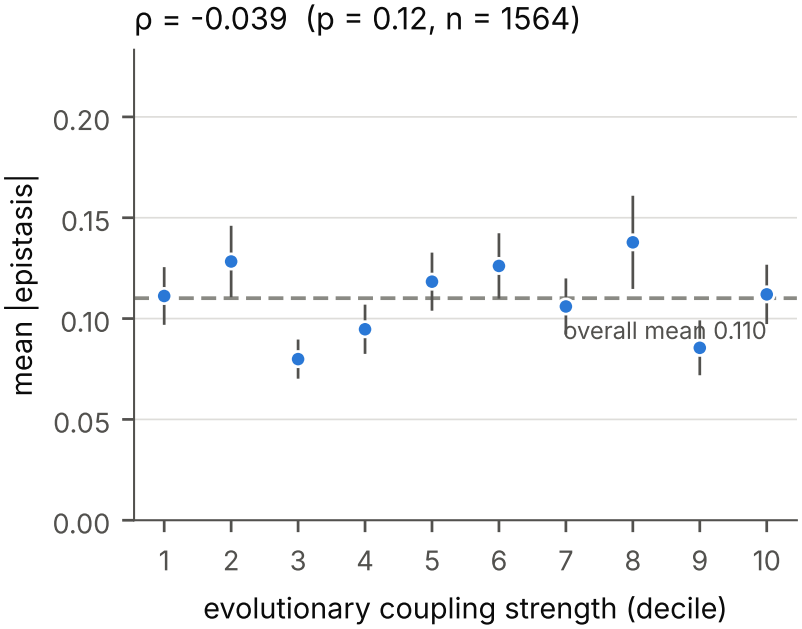
Mean absolute epistasis by decile of evolutionary coupling strength across 1,564 His3 double mutants. The dashed line is the overall mean.

### 3.5. Where measurement pays in a landscape without regions

folA is a single three-residue active site, so there is no region to hold out. Combinatorial completeness also means every damaged single-mutant background has 38 measured candidates, which, unlike His3, supports a budget of twenty assays per background. Where His3 yields 18, 3 and 0 usable backgrounds at *K* = 10, 15, 20, folA yields 22 at all three.

Here measuring the target background does pay, and the budget curve is clean (Figure 4). Few-shot local rises from 0.375 ± 0.061 at *K* = 10 to 0.419 ± 0.059 at *K* = 20, while the additive null is flat near 0.19, since it has no budget to spend. The paired advantage grows with budget, from +0.185 ± 0.052 (*t* = 3.6) through +0.214 ± 0.057 (*t* = 3.7) to +0.227 ± 0.052 (*t* = 4.3) at *K* = 10, 15, 20. Top-5 recovery improves in step, from 0.283 to 0.455.

**Figure 4:**
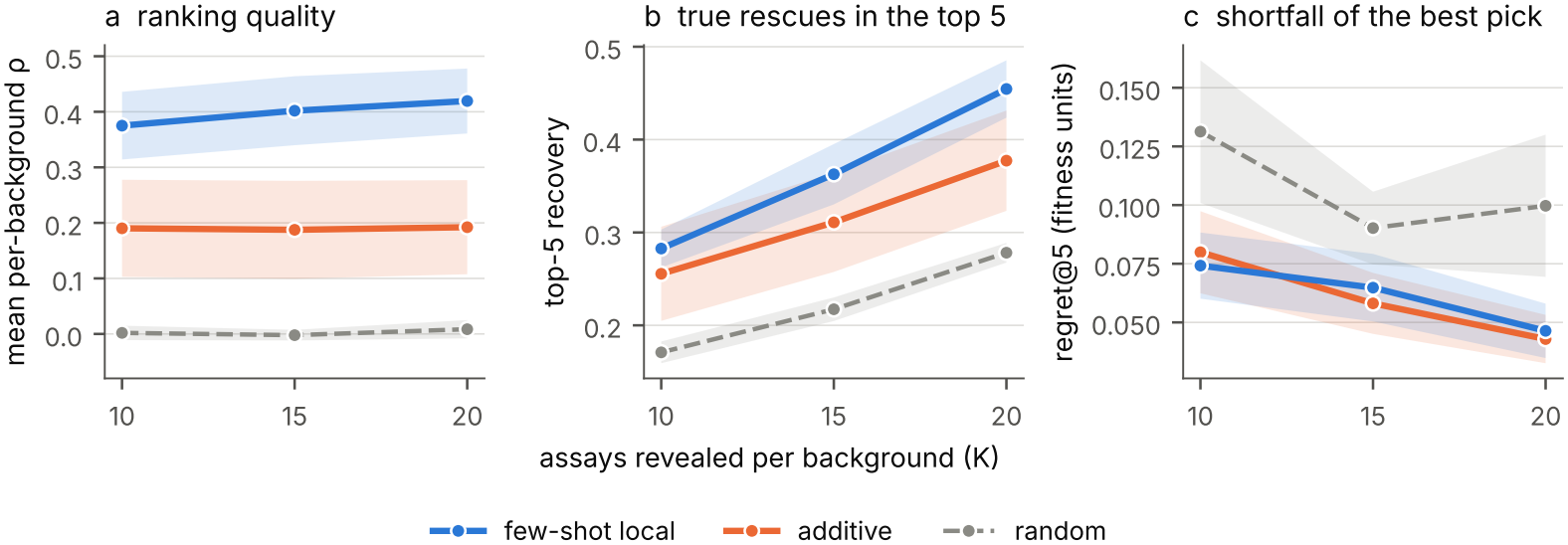
folA assay budget, 22 damaged single-mutant backgrounds, 10 seeds. (a) ranking quality, (b) true rescues recovered in the top five, (c) shortfall of the best candidate among the top five. Bands are standard errors across backgrounds.

Regret is the honest exception. Both predictors improve with budget and end level (0.043 for the additive null against 0.046 for the few-shot model at *K* = 20), because with 38 candidates even a poorly ranked list usually contains one good rescue in its top five. A reader whose decision is *which five do I assay next* gains less from the model than the correlation gap suggests.

## 4. Discussion

The two landscapes disagree about what to do, and the disagreement is informative rather than awkward. In His3, where many damaged backgrounds in a region have already been assayed, the best cheap predictor of whether a substitution will rescue a new background in that region is its average measured effect on the others, and not its effect on the wild type, which is close to uninformative. In folA, where the region is a single active site and each background has a dense set of measured neighbours, assays spent on the target background itself buy a real and growing improvement. What does not work in either landscape is pooling other backgrounds into a trained regressor. That is worse than fitting the target alone in folA, and worse than doing nothing across regions in His3.

That rescue is region-local is consistent with the view that compensation works through local structural context such as repacking, charge compensation and restored contacts, rather than through a property of the substituting residue that travels with it. Our coupling result sharpens the point in an unexpected direction. The locality is real, but it is not the locality that evolutionary couplings describe. Coupled pairs are no more epistatic than uncoupled ones in this landscape, so a model cannot be told in advance where to look.

That an untrained alignment score ends up ahead of every trained model across regions should not be read as evidence that zero-shot prediction has solved anything. At 0.380 it is a weak predictor in absolute terms, and Kolchina et al. [6] show across 53 assays that zero-shot models lose their advantage precisely on the epistatic genotypes. The two results fit together. Zero-shot scores do not capture epistasis, and trained models that appear to capture it are, under the split that matters, capturing the training set instead. What wins here wins by default.

The methodological implication is more general than the biology. Every result in Section 3.1 would have been reported as a success under the split the field normally uses, and the success would have been entirely an artefact. We do not think this is specific to His3, since any combinatorial landscape has the property that neighbouring backgrounds share candidates and features, and the number of such landscapes is growing. Where a landscape has a natural region structure, we recommend reporting both numbers and treating the region-held-out figure as the one that describes the intended application. Where it does not, as in folA, the honest alternative is to report the budget curve and to state plainly that generalisation to new positions has not been tested.

### Limitations

We use two landscapes and only one of them has multiple regions, so the claim that the segment boundary is the relevant one rests on His3 alone. The region-held-out split is the hardest available, and it is the right one for the application we describe but not for every use. A model intended only for positions already characterised faces an easier problem, and should say so. Our features are tabular and hand-built, so a representation learned across many proteins might transfer where these do not, and testing that is the natural next step. Finally, the assay-budget results rest on 22 folA backgrounds, which is enough for the paired comparisons reported but not for fine distinctions between models.

## 5. Conclusion

Rescue of a damaged protein by a second substitution is predictable within a region of a protein and not between regions, and the evolutionary couplings that might have been expected to mark epistatic positions do not. Both facts are hidden by cross-validation that groups held-out data by genetic background, a design that looks careful and leaves essentially all of the leakage in place. It inflates a gradient-boosting model from approximately zero to 0.56 and inverts its ranking against a baseline that needs no data at all. Region-held-out evaluation costs nothing to run and should be the default wherever a landscape permits it.

## Data and code availability

Both landscapes are public. All analyses run on a laptop in minutes; code, derived data tables and the console logs behind every number reported here are available at https://github.com/Rashiin/epistatic-rescue-locality.

## Footnotes

1 https://github.com/Lcarey/HIS3InterspeciesEpistasis

2 https://github.com/andreas-wagner-uzh/fitness_landscape_sampling

